# Hepatic Lipid Droplets are Hubs of Thyroid Hormone Metabolism

**DOI:** 10.64898/2026.12.23.776377

**Authors:** Eva-Maria Trautmann, Alicia Damm, Meri De Angelis, Pamela Kakimoto, Petra Mohácsik, Carmen Paredes-Yubero, Yun Kwon, Andrea Machmüller, Martin Hrabě de Angelis, Timo D. Müller, Anja Zeigerer, Balázs Gereben, Abdou Rachid Thiam, Siyoung Kim, Natalie Krahmer

## Abstract

Thyroid hormones (THs) are key regulators of physiological homeostasis. Their availability is determined systemically by the hypothalamic-pituitary-thyroid axis and locally by deiodinase-catalyzed conversion of the prohormone thyroxine (T4) to active 3,5,3′-triiodothyronine (T3) inside target cells. THs are amphipathic molecules with limited solubility in the aqueous cellular environment. How their metabolism is spatially organized in the target cells remains poorly understood. In hepatocytes, THs regulate lipid and glucose metabolism, and dysregulation of TH signaling is associated with metabolic dysfunction-associated steatotic liver disease (MASLD). Here, we uncover a previously unrecognized mechanism of spatial regulation of TH metabolism in hepatocytes, identifying lipid droplets (LDs) as hubs of TH metabolism. The type 1 iodothyronine deiodinase (D1) translocates from the endoplasmic reticulum (ER) to LDs via an N-terminal targeting domain. On LDs, D1 is catalytically active and colocalizes with its substrate T4. Molecular dynamics simulations revealed that T4 inserts more shallowly into LD monolayers than into bilayers, closer to the cytosol-facing D1 active site, making it more accessible. Consistent with this, LD formation concentrates D1 together with its optimally oriented substrate and enhances T4-to-T3 conversion in hepatocytes and in vivo in the livers of mice with MASLD. This suggests a previously unrecognized role for LDs in compartmentalizing TH metabolism and coupling cellular metabolic state to endocrine activity.

## Introduction

Thyroid hormones (THs) control a wide range of physiological processes including energy expenditure, body temperature, cardiovascular function, neural development, and cognitive performance (*1–5*). Consequently, their levels are linked to aging, longevity, and energy balance (*6*). Given their importance for whole-body physiology, TH levels must be tightly controlled. The thyroid gland secretes predominantly the prohormone L-thyroxine (T4). Because THs are amphipathic molecules with limited aqueous solubility, they circulate bound to carrier proteins (*7*) and enter target cells through specialized membrane transporters (*8, 9*). Within these cells, T4 must be converted to L-3,5,3′-triiodothyronine (T3) by outer-ring deiodination. T3 binds the TH receptor (TR), inducing transcription of metabolic target genes (*10*) and positively regulating deiodinase expression (*11, 12*). Hormone action therefore depends not only on the supply determined by the hypothalamic-pituitary-thyroid (HPT) axis, but on the conversion of T4 to T3 inside target cells.

This conversion is catalyzed by type 1 and type 2 iodothyronine deiodinases (D1 and D2). The type 3 enzyme (D3) instead inactivates T4 and T3 by inner-ring deiodination, and D1 additionally clears reverse T3 (rT3) (*13*) (for an overview of reactions, see Fig. S1). The enzymes are expressed in distinct tissues. D1 is the dominant form in liver, kidney, and thyroid, and D2 in brain, brown adipose tissue, skeletal muscle, and pituitary (*14*). This distribution allows tissues to regulate local T3 concentrations. The fact that thyroid-stimulating hormone (TSH) and T4 together explain little of the variation in circulating free T3 (*6, 15*), and that T4 monotherapy fails to restore physiological function in a subgroup of hypothyroid patients (*16, 17*), highlights the importance of these intracellular mechanisms that regulate T3 production downstream of the hormone supplied by the circulation. However, how deiodinase activities and substrate flux are regulated remains poorly understood.

The liver is both a major site of peripheral T4-to-T3 conversion and a principal target of TH action, where THs are key regulators of lipid and glucose metabolism (*18, 19*). Disrupted hepatic TH signaling is linked to metabolic dysfunction-associated steatotic liver disease (MASLD) (*20*), and the liver-selective TRβ agonist resmetirom was recently approved for metabolic dysfunction-associated steatohepatitis (MASH) (*21*). In liver, D2 activity is undetectable (*22*) and D1 is the only enzyme that can activate T4, so hepatic T3 production must proceed through it. D1 has a lower Michaelis constant (Kₘ), defined as the substrate concentration required for half-maximal enzyme activity, for rT3 (0.2–0.5 µM) than for T4 (∼2 µM) (*22–24*). Hepatic T4 levels exceed rT3 levels approximately 75-fold on a molar basis (*25*), predicting roughly tenfold greater T4 turnover if maximal rates and substrate accessibility are comparable. However, these Km values derive from assays with substrate supplied in solution and may not reflect substrate availability within cells. In intact cells, D1 converts T4 to T3 even when free T4 concentrations are several orders of magnitude below its Km (*24, 26*). This suggests that intracellular compartmentalization may facilitate D1 access to T4 and thereby promote hepatic T3 production. It remains unclear how THs are distributed among cellular compartments and how this distribution affects substrate access and turnover.

Strikingly, in systematic organelle maps of liver tissue (*27, 28*), we identified D1, previously reported to localize to the plasma membrane (*12, 29*), on lipid droplets (LDs). LDs store neutral lipids in a hydrophobic core bounded by a phospholipid monolayer (*30*) whose packing defects expose the hydrophobic lipids and regulate protein insertion (*31, 32*). Because THs are amphipathic and poorly water-soluble, we reasoned that the LD surface could serve as a hub for TH metabolism. This prompted us to explore the spatial organization of TH metabolism in hepatocytes and whether LDs can serve as a hub to adjust TH activation to metabolic state and energy storage.

## Results

### D1 Associates with Lipid Droplets via the Early ERTOLD Pathway

To systematically map protein localization in hepatocytes, we previously generated an organelle-proteomic map in mice with humanized livers fed either a standard or high-fat, high-fructose (HFHF) diet, using our C-COMPASS pipeline (*27*). Organelles from livers were separated by density centrifugation, the distribution of proteins across fractions was quantified by liquid chromatography-tandem mass spectrometry (LC-MS/MS), and subcellular localization was assigned proteome-wide with C-COMPASS, a neural network classifier trained on organelle marker profiles (Fig. S2A). C-COMPASS assigned human D1 to two compartments, the ER and LDs, and the LD-assigned pool increased on the HFHF diet (Fig. 1A and B). Consistent with these findings, D1 was also enriched in the buoyant, LD-containing top fractions of the gradients of an independent experiment from high-fat diet-fed mice (*28*) (Fig. S2B), independently indicating D1 localization to LDs in mouse liver.

**Figure 1.**
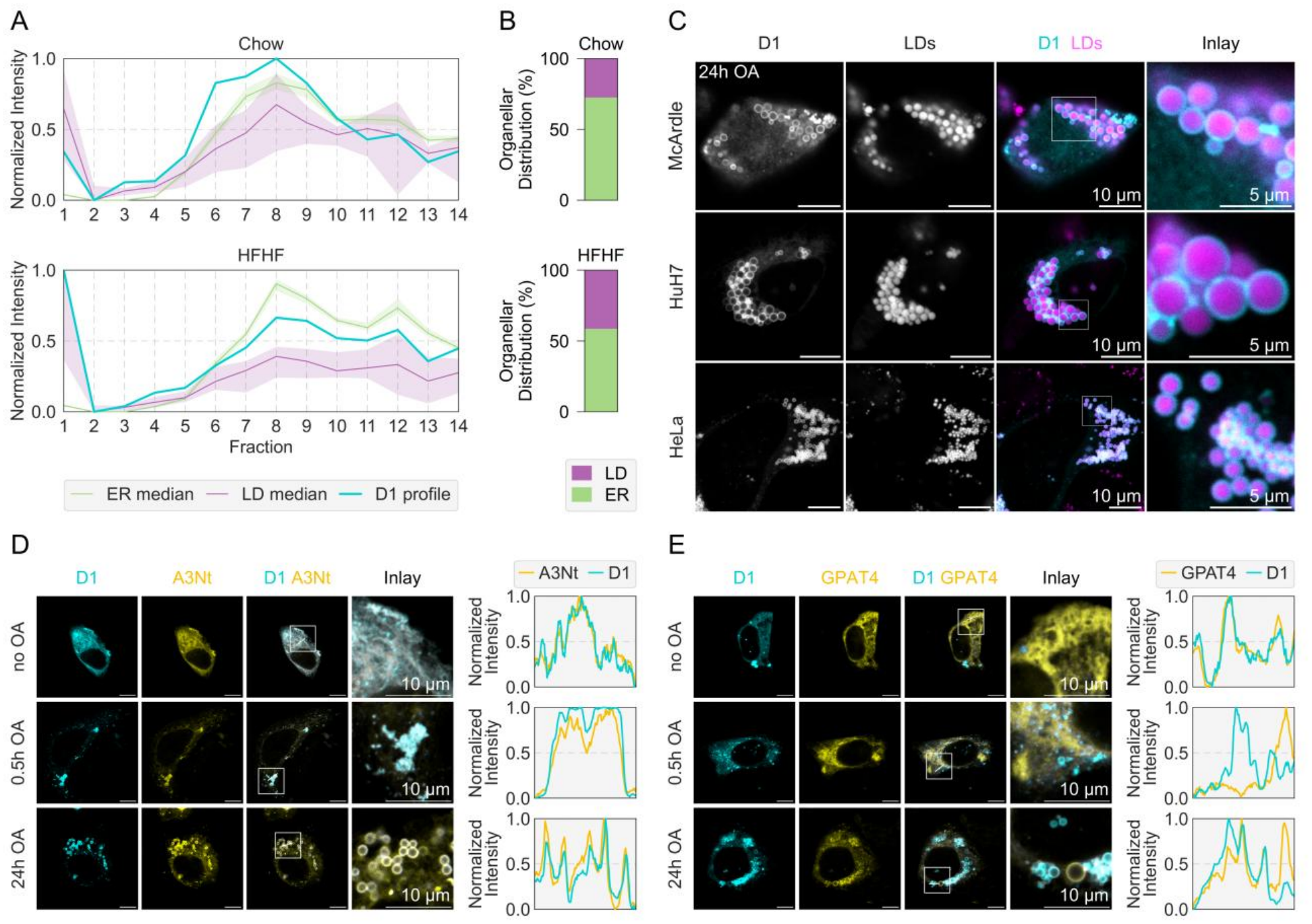
D1 targets LDs via the early ERTOLD pathway. (A) Protein correlation profiles of D1 from liver tissue of mice with humanized livers, overlaid with median organelle marker profiles for the ER and LDs from Haas et al. (*27*) under Chow and high-fat, high-fructose (HFHF) diets for 5 weeks. Protein abundance (scaled 0-1) is plotted across density gradient fractions. The D1 profile represents the median of 3-4 biological replicates. Organelle marker profiles represent the median of marker sets, with individual protein curves overlaid as semi-transparent lines. (B) C-COMPASS localization predictions for ER and LD under Chow and HFHF conditions, showing the relative distribution of D1 between compartments. (C) Live-cell confocal imaging of indicated cell lines expressing hD1-U126C-tGFP and stained with LipidTOX deep red. Cells were treated with 0.5 mM oleic acid (OA) for 24 h. Scale bars, 10 μm; insets, 5 μm. (D-E) Live-cell confocal imaging of McArdle cells co-expressing hD1-U126C-tGFP with either A3Nt-mCherry or GPAT4-mCherry. Cells were treated with 0.5 mM OA for the indicated time points. Scale bars, 10 μm. Line plots show fluorescence intensity profiles of both channels along the line indicated in the overlay images. All images are representative of at least three independent experiments.

D1 is absent from published LD proteomes, which are derived largely from cultured cells (*33, 34*). We suspected that this reflects a limitation of those systems. D1 is a selenoprotein whose translation requires recoding of an in-frame UGA codon to selenocysteine by a selenocysteine insertion sequence (SECIS), a stem-loop in the 3′ untranslated region of its mRNA (*35*), and its expression in cultured cells is very low, with no detectable protein level reported in any cell line in the Human Protein Atlas (*36*). All antibodies we tested lacked specificity and D1 was undetectable by proteomics in all the lines we tested. We therefore could not validate localization by endogenous tagging in these cell lines. Therefore, to validate LD localization by an orthogonal approach, we expressed human D1 bearing a C-terminal turbo (t)GFP tag and a cysteine in place of the catalytic selenocysteine (D1-U126C), a substitution that increases translation while partially preserving activity (*37*). After induction of LD formation with oleate, D1-tGFP localized to LDs in rat McArdle, human HuH7, and HeLa cells, as did D1 carrying a smaller FLAG tag (Fig. 1C and Fig. S2C). Thus, D1 targets LDs independently of cell type and tag size. Since D1 has been reported to reside at the plasma membrane (*12, 29*), we co-expressed D1 with ConMem, a synthetic ER-to-plasma membrane marker (*38*). D1 overlapped with the ER signal but showed no detectable overlap with the plasma membrane signal (Fig. S2D). In concordance, DeepLoc 2.1 likewise assigned high ER and low plasma membrane probabilities to both mouse and human D1 (*39*) (Fig. S2E). Together, our data indicate that D1 localizes to both the ER and LDs in human and mouse tissues and cell lines, at endogenous and overexpressed levels, with and without epitope tags.

We next asked how D1 reaches LDs. Proteins can access LDs either directly from the cytosol (CYTOLD pathway) or via the ER (ERTOLD pathway), with early ERTOLD proteins relocating during LD biogenesis and late ERTOLD proteins being recruited to mature LDs (*40, 41*). The dual ER and LD distribution of D1 in our proteomic data pointed to the ERTOLD route. To distinguish early from late recruitment, we co-expressed D1 with a marker of each pathway in McArdle cells and followed their recruitment during LD formation. Before LD induction, D1 colocalized in the ER with both the early ERTOLD marker A3Nt-mCherry, the LD-targeting domain of ACSL3 (*42*), and the late ERTOLD marker GPAT4-mCherry (*43*) (Fig. 1D and E). Upon induction, D1 translocated to nascent LDs together with A3Nt, whereas GPAT4 was targeted later. Thus, D1 is recruited to nascent LDs through the early ERTOLD pathway.

### An N-Terminal Helix of D1 Is Necessary and Sufficient for LD Targeting

No experimental structure of D1 is available. A homology model of D1 built from the crystal structures of the catalytic core of D3 (*44*), together with sequence and functional analyses (*45*), indicates that D1 forms a homodimer with two thioredoxin-fold catalytic cores (residues ∼40 to 200), each harboring an active-site selenocysteine. An N-terminal hydrophobic segment (residues ∼6 to 32), which has been described as a transmembrane domain (*46, 47*), positions the catalytic domain on the cytosolic face (Fig. S3A). To test whether this helix mediates LD targeting, we expressed either this helix alone (residues 1 to 32, H1) or D1 lacking this domain (D1Δ1-32) in oleate-loaded McArdle cells. Deletion of the helix abolished LD localization, whereas the helix alone was sufficient for targeting (Fig. 2A), indicating that the N-terminal helix is the LD-targeting determinant of D1.

**Figure 2.**
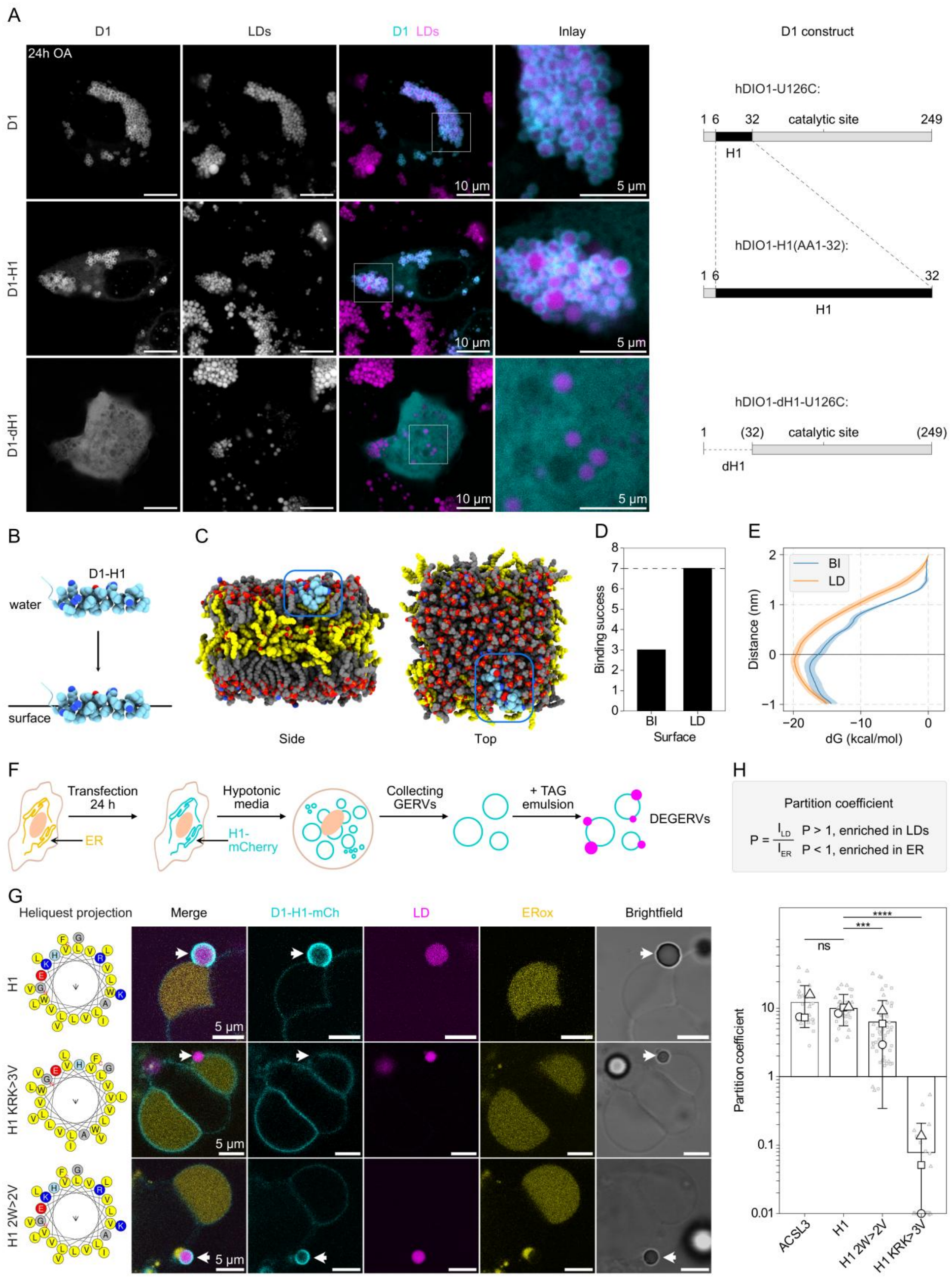
D1 targets LDs via an N-terminal helix with preference for monolayer binding. (A) Live-cell confocal imaging of McArdle cells expressing full-length hD1-U126C-tGFP, the isolated N-terminal helix (hD1-H1-mCherry), or a construct lacking H1 (hD1-dH1-U126C-mCherry), stained with BODIPY493/503 or LipidTOX deep red. Cells were treated with 0.5 mM OA for the indicated time points. Scale bars, 10 μm; insets, 5 μm. (B) Schematic representation of the D1 H1 helix transitioning from an aqueous environment to the surface of lipid droplets. (C) All-atom molecular dynamics (MD) simulations showing insertion of the D1 H1 helix into an LD monolayer containing 5 mol% triglycerides. Side and top views at 0 and 1 μs are shown. D1 is depicted in sky blue, lipids in grey, TAG acyl chains in yellow, and glycerol groups in red. (D) Quantification of D1 H1 binding to LD monolayers (LD) and bilayers (BI) across seven independent MD simulations. (E) Free energy profiles (ΔG) as a function of D1 H1 distance from monolayer or bilayer membranes. The reported PMF is the mean of the five block PMFs, and the shaded region indicates the standard deviation across blocks. (F) Schematic of the *in vitro* DEGERV assay used to assess protein partitioning between LD monolayers and ER bilayers. (G) Helical wheel projections (HeliQuest) of D1 H1 and indicated mutants, alongside confocal imaging of corresponding D1-H1-mCherry constructs in DEGERVs. LDs are labeled with TAG-NBD and the ER lumen is visualized by co-transfection with ERox. Scale bars, 5 μm. (H) Quantification of organelle partitioning coefficients for indicated constructs. Center lines indicate the mean (n = 3 independent experiments); error bars represent s.d. Statistical significance was assessed using the non-parametric Mann-Whitney U test with Holm correction for multiple comparisons (*** p < 0.001, **** p < 0.0001, ns p > 0.05). All images are representative of at least three independent experiments.

To investigate why the helix prefers monolayers, we performed all-atom molecular dynamics (MD) simulations of residues 1 to 32 in ER-like phospholipid bilayers and in LD-like phospholipid monolayers (Fig. 2B and C, and Fig. S3B). In both cases, the helix associated peripherally with the water-lipid interface and inserted shallowly into both the monolayer and bilayer. These results are consistent with DeepLoc 2.1 predictions of peripheral rather than transmembrane association for D1 (Fig. S2E). In independent simulations, rapid insertion from water was observed in all seven monolayer simulations, but in only three of seven bilayer simulations (Fig. 2D). Additionally, free energy profiles obtained by umbrella sampling showed that peripheral insertion of the helix is energetically more favorable and occurs at a shallower depth in the monolayer compared with the bilayer (Fig. 2E). Rapid insertion from water into monolayers is likely facilitated by their higher density of lipid packing defects, which favor shallow helix insertion (*48*), while the thermodynamic preference for monolayers reflects direct contacts between the helix and triglycerides observed in the LD simulations. MD simulations of full-length D1 showed the same interfacial orientation as the membrane domain alone on the LD monolayer (Fig. S3C), confirming that the N-terminal helix mediates membrane binding of the full-length protein.

To evaluate this predicted monolayer preference experimentally, we used droplet-embedded giant ER vesicles (DEGERVs), a minimal reconstitution system that presents an ER-like bilayer and an LD-like monolayer within a single membrane system (*31, 49*) (Fig. 2F). GERVs were generated from ER membranes extracted from HeLa cells co-expressing D1-H1-mCherry and the ER lumenal marker ERox, then fused with artificial triacylglycerol droplets. D1-H1-mCherry partitioned more strongly to the monolayer than to the bilayer, to an extent comparable to that of the ERTOLD protein ACSL3 (Fig. 2G-H). Thus, the D1 N-terminal helix associates preferentially with an LD-like monolayer in a reconstituted membrane.

Which features of the helix mediate this preference? Helical wheel projections, structure predictions, and the MD simulations together described a helix with a short hydrophilic stretch and an extended hydrophobic surface containing multiple leucines and valines as well as two tryptophans, with positively charged residues clustered at the helix boundary (Fig. 2G). Both features are conserved across mammals (Fig. S3D). Because bulky hydrophobic residues and positively charged residues have each been reported to confer monolayer preference (*50*), we disrupted them separately. Substitution of the charged residues at positions 11, 12, and 27 with valine (KRK>3V) strongly reduced LD localization, whereas substitution of both tryptophans with valine (2W>2V) had only a slight effect on localization and left the mutant mainly localized at LDs (Fig. 2G-H). Thus, the positively charged residues are required for stable LD association, through electrostatic interactions with phospholipid headgroups, whereas the conserved tryptophans contribute to it but are dispensable. Together, these results identify the D1 N-terminus as a monolayer-selective hydrophobic helix that is both necessary and sufficient for LD targeting.

### D1 co-localizes with thyroid hormones at LDs

Next, we asked whether D1 co-localizes with its substrate T4 at LDs and whether the product T3 accumulates there. THs are amphipathic molecules consisting of two iodinated aromatic rings that form a hydrophobic core and polar functional groups derived from the amino acid backbone (Fig. 3A and B). Based on this chemical structure, they are predicted to have limited solubility in the aqueous phase and to preferentially partition into lipid interfaces. To test where in the cells THs accumulate and whether they are also present on LDs *in vivo,* we fractionated liver tissue into cytosolic, membrane, and LD fractions from mice fed a high-fat diet (HFD) for 12 weeks, a condition in which hepatic LD accumulate, and quantified T3 and T4 by LC-MS/MS (*51*) (Fig. 3C). T4 exceeded T3 in total liver extracts as previously reported (Fig. 3D) (*52*). When we assessed the levels in the subcellular fractions, both hormones were nearly absent from the cytosolic fraction but enriched in the membrane and LD fractions (Fig. 3E-F), consistent with their predicted affinity for lipid interfaces. Whereas T4 was more abundant in the membrane fraction, T3 was relatively enriched at LDs, resulting in a significantly higher T3/T4 ratio on LDs compared to membranes (Fig. 3G). Given that D1 converts T4 to T3 and prefers monolayers of LDs over membrane bilayers, this shift in the T3/T4 ratio at LDs would be consistent with local T4-to-T3 conversion occurring at the LD surface. rT3, a preferred substrate of D1 in vitro, could not be detected, suggesting that its abundance was below the detection limit. Thus, D1 and both its substrate and product are present at LDs, and the hormone composition of the LD surface is shifted toward the product of the reaction that D1 catalyzes.

**Figure 3.**
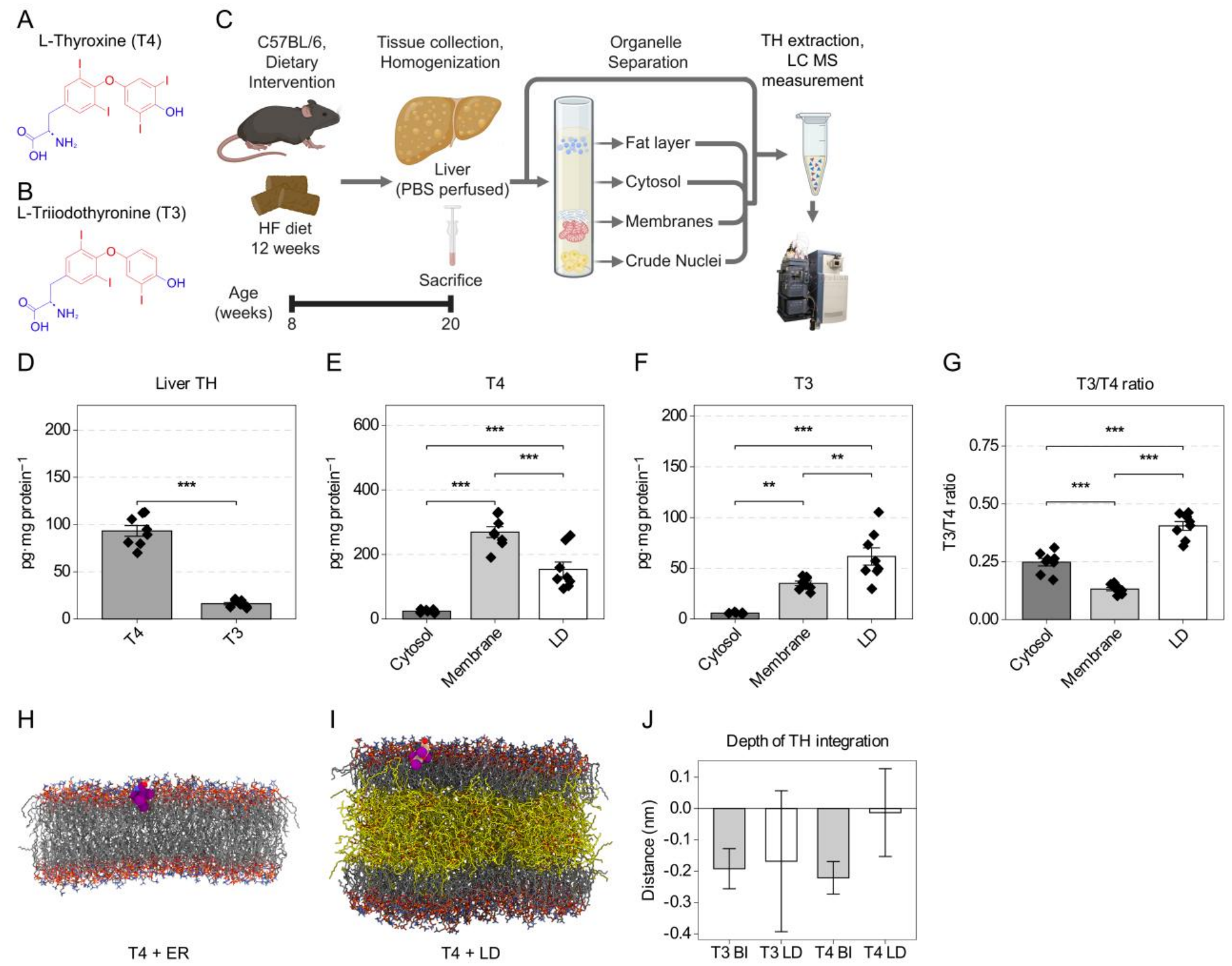
D1 co-localizes with T3 and T4 on LDs. (A-B) Chemical structures of T4 and T3, with hydrophilic and hydrophobic regions indicated. (C) Schematic of the cellular fractionation workflow followed by LC-MS/MS analysis of thyroid hormones (THs). (D) Hepatic T3 and T4 levels measured by LC-MS/MS. (E-F) Quantification of T3 and T4 levels in subcellular fractions. (G) T3/T4 ratio across subcellular fractions. Bars indicate the median (n = 8 mice); error bars represent SEM. Statistical significance was assessed by a paired two-sided t-test (D) and by one-way ANOVA followed by Tukey’s post hoc test (E-G) (*** p<0.001, ** p<0.01). (H-I) All-atom MD simulations showing insertion of T4 into an LD monolayer containing 5 mol% triglycerides or a phospholipid bilayer. Side views at 300 ns are shown. T4 is depicted in purple, except for the nitrogen (blue) and oxygen atoms (red). Lipids are depicted in grey, TAG acyl chains in yellow, and glycerol groups in red. (J) Depth of TH integration during MD simulations into the LD monolayer or phospholipid bilayer. Center lines indicate the mean; error bars represent the s.d.

How do THs partition and intercalate into LDs? We performed all-atom MD simulations of T3 and T4 in LD-like phospholipid monolayers and in membrane bilayers. Both hormones associated spontaneously and rapidly with the lipid interface in both environments (Fig. 3H and I and Fig. S3E). At the monolayer, THs intercalated into the phospholipid headgroup region and did not partition into the hydrophobic triacylglycerol core. In monolayers as well as in bilayers, they adopted a stable interfacial orientation, with the iodinated aromatic rings inserted into the hydrophobic lipid phase and the polar groups facing the aqueous headgroup region. Both hormones inserted less deeply into the monolayer than into the bilayer, and this reduction was significantly larger for T4 than for T3 (Fig. 3J). The shallower positioning in monolayers places the iodinated rings of T4 close to the aqueous phase at the LD surface, where the cytosol-facing active site of D1 is located, while T3 remains more embedded. This orientation might selectively facilitate T4 binding and turnover by D1 at the LD surface compared to bilayers. In summary, the co-localization of D1 with T4 and T3 at the LD surface, combined with the shallow insertion of T4 within the LD monolayer, suggests that the LD monolayer provides an environment that concentrates both the enzyme and the substrate in an orientation that may facilitate T4 access to the D1 active site and promote turnover.

### LD Formation Promotes Thyroid Hormone Activation

Because D1 and T4 colocalize at the LD surface and the elevated T3/T4 ratio there suggests local T3 production, we next tested whether LD-localized D1 is catalytically active. We fractionated livers from HFD-fed mice and determined D1 abundance by quantitative proteomics and deiodinase activity by incubating the fractions with ^125^I-labeled T4 and quantifying the release of free iodide (*53*) (Fig. 4A). D1 activity was more than twofold higher in the LD fraction than in the membrane fraction (Fig. 4B) and abolished by propylthiouracil (PTU), which inhibits D1 but not the other deiodinases, confirming that D1 catalyzed the measured deiodination (Fig. S4). After normalizing activity to D1 protein levels in the fractions, however, this difference was no longer significant (Fig. 4C). This indicates that D1 adopts a catalytically active conformation at LDs, but its specific activity is not higher than at membranes, and the greater activity of the LD fraction reflects the larger amount of enzyme present there.

**Figure 4.**
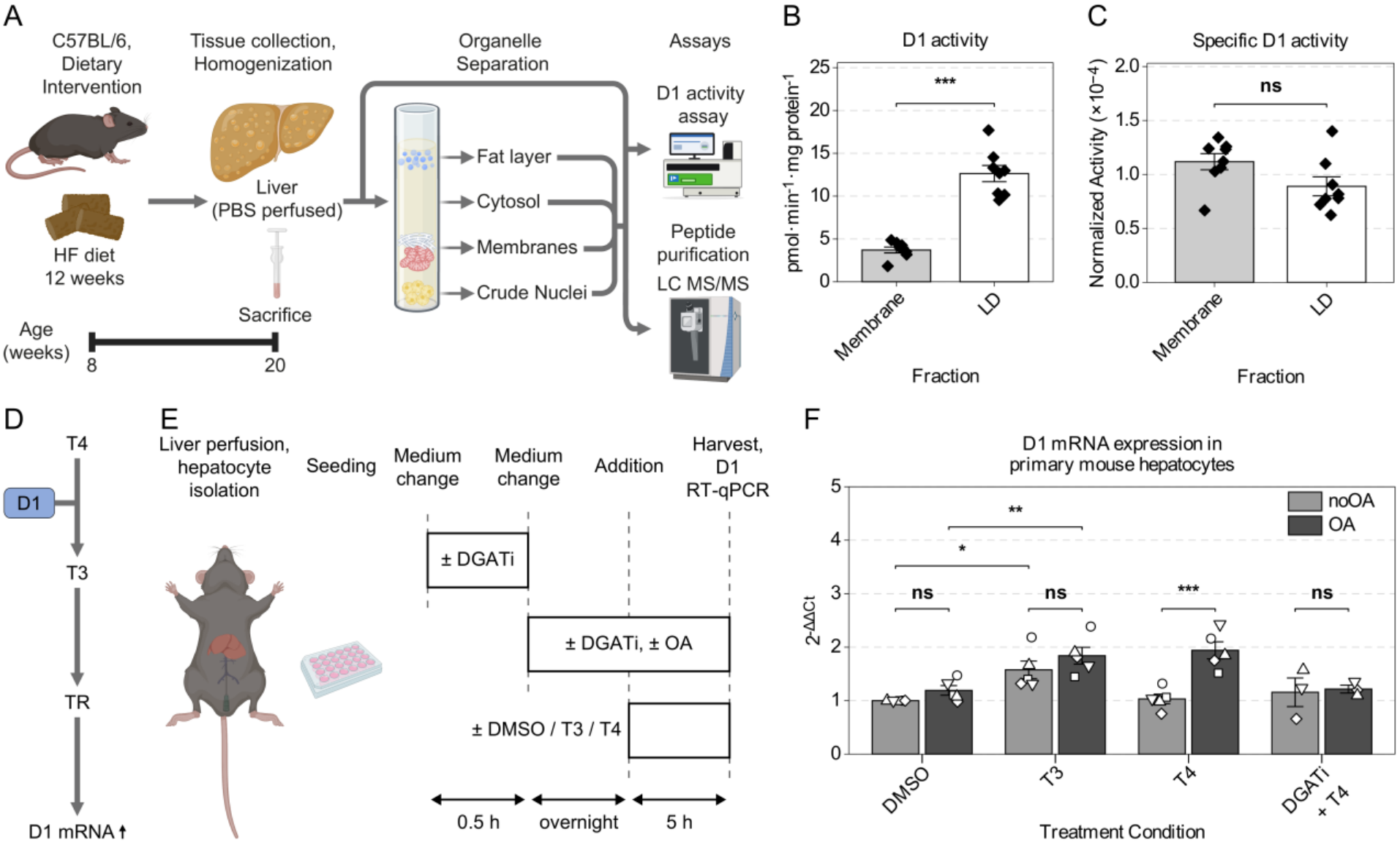
D1 is active on LDs and LD formation enhances T3 production. (A) Schematic of subcellular fractionation of mouse liver followed by D1 activity assay and protein quantification by LC-MS/MS. (B-C) D1 activity measured in LD and membrane fractions using a deiodination assay. Activity was quantified by ^125^I release and normalized either to total protein input or to D1 abundance determined by LC-MS/MS (n = 8 per group). Statistical significance was assessed using a paired, two-sided t-test (*** p < 0.001, ns p ≥ 0.05). (D) Simplified schematic illustrating regulation of D1 mRNA in hepatocytes as a readout of TR-mediated TH action. (E) Experimental workflow for isolation of primary hepatocytes and treatment conditions before quantification of D1 mRNA, reflecting intracellular T3 levels and D1 activity. (F) D1 mRNA levels under the indicated treatment conditions (0.5 mM oleic acid, 5 µM DGATi each, 0.1 µM T3, 0.7 µM T4), expressed as 2^−ΔΔCt relative to 18S rRNA and normalized to the DMSO, no-oleic-acid condition of the same hepatocyte preparation (set to 1). Each symbol is the mean of three technical replicates from one preparation; n = 5 independent hepatocyte preparations from 5 mice, except for the T4 + DGATi conditions (n = 3). Center lines indicate the mean; error bars represent SEM across preparations.

The conditions of the assay differ from those inside a cell and could prevent us from detecting compartment-specific differences in catalysis. First, T4 is delivered in ethanol, which solubilizes the hydrophobic substrate and gives it direct aqueous access to the enzyme, bypassing the membrane partitioning step that regulates substrate availability inside cells. In addition, the assay depends on dithiothreitol to regenerate the catalytic selenocysteine, whereas the identity and location of the physiological reducing system for D1 have not been established. To assess how LD formation influences T4-to-T3 conversion in a cellular context, we therefore developed an assay in primary mouse hepatocytes, which express endogenous D1. As a readout of intracellular T3 production, we measured D1 mRNA by qPCR, exploiting the positive autoregulation of D1 transcription by TRs (*54*) (Fig. 4D).

In hepatocytes without LDs, T3 induced D1 expression whereas T4 had little effect, consistent with limited T4-to-T3 conversion under basal conditions. However, oleate-induced LD formation significantly enhanced *D1* induction by T4, indicating increased intracellular T3 production and D1 activity. Coincubation with DGAT1 and DGAT2 inhibitors (*55–57*), which block triglyceride synthesis and prevent LD formation in the presence of oleate, abolished this effect (Fig. 4E-F). Thus, LDs rather than fatty acid availability are required for efficient T4-to-T3 conversion in intact hepatocytes, which together with the activity measurements indicates that LDs provide an environment favoring substrate turnover rather than altering the catalytic activity of D1 itself.

### Hepatic lipid accumulation in MASLD is associated with a higher hepatic T3/T4 ratio

Our cell-based experiments demonstrated that LD formation enhances T4-to-T3 conversion in primary hepatocytes. To examine whether LD accumulation is associated with enhanced T4-to-T3 conversion *in vivo*, we analyzed TH metabolism in the Gubra Amylin NASH (GAN) mouse model of MASLD (*58, 59*). The GAN diet contains high levels of fat, fructose, and cholesterol and induces progressive hepatic steatosis. Over 27 weeks on the GAN diet, liver weight and hepatic triacylglycerol content increased progressively (Fig. 5A, Fig.S5A), in parallel with an increase in fibrosis (Fig. S5B-D) and inflammation markers in the liver proteome (Fig. S5E-G).

**Figure 5.**
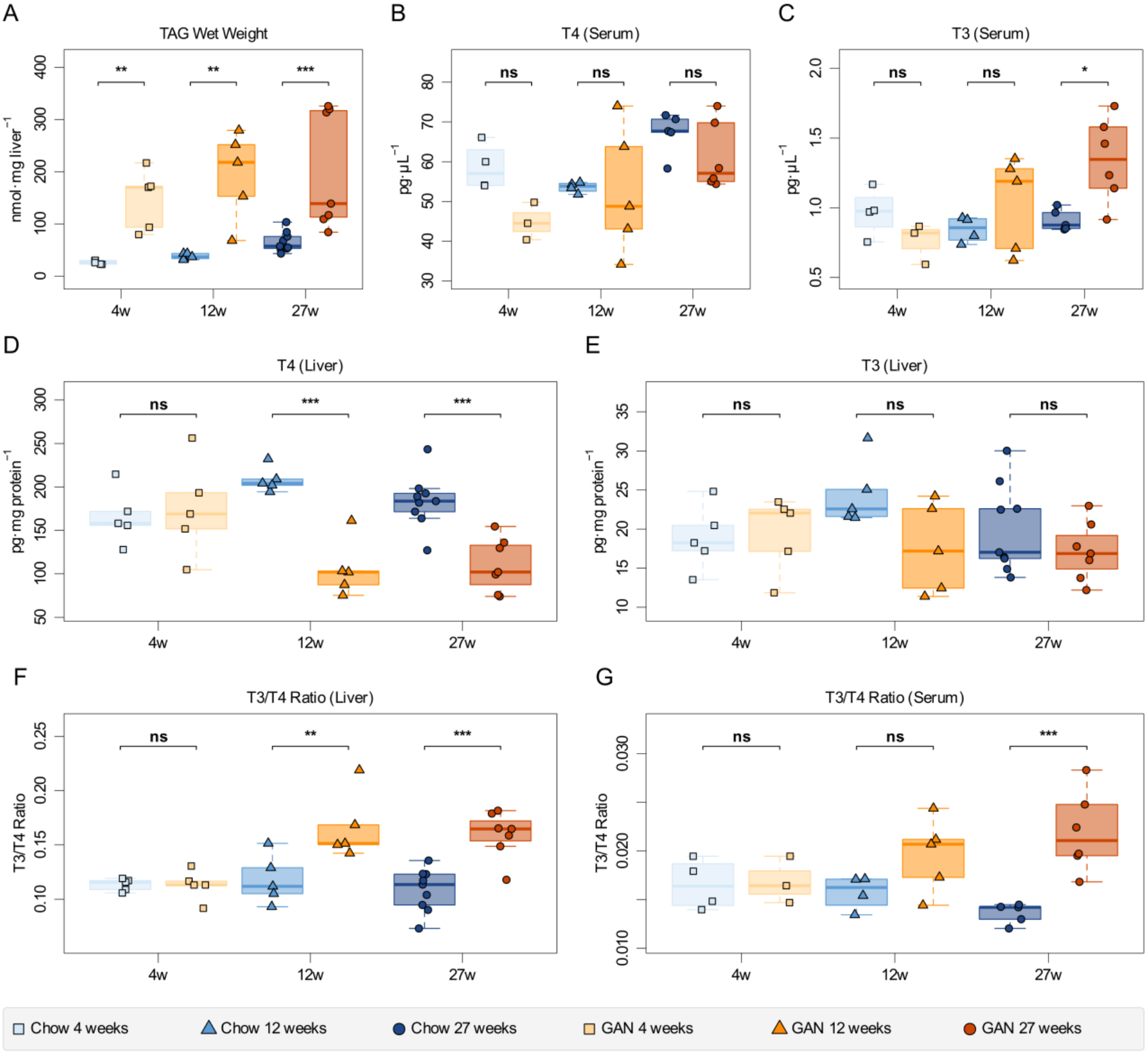
Lipid accumulation in MASLD is associated with increased TH activation upon LD accumulation. (A) Hepatic triacylglycerol (TAG) levels measured by a bioluminescent assay in liver tissue from mice fed a GAN diet for 4, 12, and 27 weeks, compared to age-matched controls. (B-C) Serum T4 and T3 concentrations measured by LC-MS/MS in GAN diet-fed mice relative to age-matched controls across the indicated time points. (D) Hepatic T4 concentrations measured by LC-MS/MS in GAN diet-fed mice relative to age-matched controls across the indicated time points. (E) Hepatic T3 concentrations measured by LC-MS/MS in GAN diet-fed mice relative to age-matched controls across the indicated time points. (F) Hepatic T3/T4 ratio across the indicated time points in GAN diet-fed mice compared to controls. (G) Serum T3/T4 ratio across the indicated time points in GAN diet-fed mice compared to controls. Box plots indicate the median (center line), interquartile range (box), and 1.5× interquartile range (whiskers); n = 3-9 biologically independent animals per group (liver: n = 5-9; serum: n = 3-6). Statistical significance was determined by two-way ANOVA with post hoc emmeans test, Holm correction with 3 contrasts (*** p<0.001, ** p<0.01, * p<0.05, ns p≥0.05).

During disease progression, total circulating T4, T3, and rT3 remained stable relative to age-matched controls, with a slight increase in T3 (Fig. 5B and C, and Fig. S5H). Hepatic D1 abundance was likewise unchanged, and D2 and D3 remained undetectable by proteomics (Fig. S5I-K). Intrahepatic hormone concentrations, by contrast, changed selectively. Hepatic T4 declined progressively, reaching significantly lower levels after 12 and 27 weeks of GAN feeding (Fig. 5D), whereas hepatic T3 was unchanged (Fig. 5E), increasing the hepatic T3/T4 ratio (Fig. 5F). The serum T3/T4 ratio was also higher at 27 weeks (Fig. 5G). Thus, hepatic T4 declines at MASLD stages with moderate fibrosis while T3 is largely maintained, raising the hepatic T3/T4 ratio in the absence of changes in D1 abundance. Together with the LD-dependent increase in T4-to-T3 conversion that we observed in liver fractions and in primary hepatocytes, these findings are consistent with LD accumulation sustaining local T3 production as hepatic T4 availability falls.

## Discussion

Here we identify LDs as hubs of TH metabolism in hepatocytes. D1 is recruited to nascent LDs through the early ERTOLD pathway via an N-terminal helix. There, D1 colocalizes with T4 and T3 at the phospholipid monolayer, and LD formation enhances T4-to-T3 conversion in primary hepatocytes and in vivo. Because T3 in turn regulates hepatic lipid and glucose metabolism by inducing gene expression through its nuclear receptor, we propose that LD-dependent TH activation forms a physiologic feedback loop in which lipid accumulation increases local T3 production, which then acts on the pathways that generate and consume lipids and control metabolic rates.

How does the LD surface promote turnover? The intrinsic activity of the D1 enzyme does not change at the LD monolayer compared to bilayers. With substrate supplied in solubilized form, D1 activity per unit enzyme was the same in LD and membrane fractions. Because D1 requires homodimerization to be catalytically active (*60*), its activity in both fractions suggests that it is present as a homodimer at LDs as well as at membranes. In cells, however, THs insert differently into monolayers and bilayers. T4 inserted less deeply into the LD monolayer in our simulations, which lowers the energetic barrier to its extraction into the cytosol-facing active site. Lipid packing defects, which alter lateral diffusion coefficients in monolayers relative to bilayers (*61*), may further increase the frequency of enzyme-substrate encounters and enhance catalytic turnover. A comparable spatial organization has been described for ACSL/Fat1 (*62*), whose LD targeting provides access to lipid-associated substrates, suggesting that concentrating enzymes at LD surfaces is a general strategy for optimizing the turnover of hydrophobic substrates. An alternative and not mutually exclusive possibility is that LDs provide access to the reducing equivalents that regenerate the catalytic selenocysteine; in our assay these were supplied as dithiothreitol. The physiological reductant remains unknown and specific redox environments of compartments (*63*) might be a factor influencing the regeneration speed and therefore the catalytic turnover.

These findings add intracellular compartmentalization as an additional level to the established levels of TH control. Regulation by the HPT axis, circulating carriers, and tissue-specific deiodinase expression is well described, but does not explain the weak correlation between circulating T4 and T3 or the insufficiency of T4 monotherapy (*6, 15, 64*). LD-dependent recruitment of D1 is one such additional determinant, tying local T3 production to the metabolic state of the cell rather than to hormone supply alone.

Is this adaptation sustained in disease? In the GAN model at 27 weeks, a stage of early-to-moderate fibrosis (*58*), intrahepatic T4 declined while T3 was maintained, raising the T3/T4 ratio at unchanged D1 abundance and circulating T4. This is consistent with LD-recruited D1 sustaining local T3 production as substrate availability falls. The response is unlikely to be open-ended. In advanced disease, redox imbalance may restrict D1 activity, and changes in phospholipid composition or monolayer packing as LDs enlarge could alter the environment that supports D1 anchoring and T4 accessibility. The decline in hepatic TH metabolism reported in late-stage disease and cirrhosis (*65, 66*) may reflect the failure of this control.

Several questions remain. What does liver D1 activity contribute to whole-body TH homeostasis? Pharmacological inhibition of D1 reduced circulating T3 levels by approximately 25-30% in T4-treated patients (*67, 68*), while kinetic modelling predicted that hepatic D1 accounts for approximately one-third of extrathyroidal T3 production in euthyroid humans (*24*). However, mice with reduced or absent D1 maintain normal T3 levels (*13, 69*), indicating compensation by other pathways, most likely D2. Human D1 polymorphisms and variants nonetheless associate with altered circulating T3 (*70–72*), and liver-specific D1 deficiency exacerbates MASLD progression (*73*), suggesting a role that becomes apparent under metabolic stress and may not be fully recapitulated in rodents. How much does LD-localized D1 contribute to T3 production relative to rT3 clearance? D1 shows higher catalytic efficiency toward rT3 than T4 in vitro (*74*), but those measurements supply substrate in free solution, whereas in cells the orientation of the hormone within a lipid layer regulates its accessibility. Hepatic T4 far exceeds rT3, which was very low in serum and undetectable in liver in our measurements, so T4 activation is likely the predominant hepatic D1 reaction.

In summary, our findings indicate a new level of TH regulation based on intracellular spatial organization. By colocalizing D1 with its substrate at a phospholipid monolayer, and by providing a biophysically favorable environment for interfacial catalysis, LDs enhance local T4-to-T3 conversion and couple lipid storage to hormone activation. More broadly, they extend the role of LDs beyond energy storage to organelles that integrate metabolic state with endocrine signaling.

## Methods

### Mouse model

All animal procedures were approved by the government of Upper Bavaria (ROB-55.2-2532.Vet_02-21-59, ROB-55.2-2532.Vet_02-22-64) and carried out in accordance with institutional guidelines. Male C57BL/6 mice were housed under specific pathogen-free conditions on a 12 h light/dark cycle at 22°C. Mice had ad libitum access to standard Chow (Altromin, 1314), GAN diet (Research Diets, D09100310i), low-fat diet (Ssniff E15748), or high-fat diet (Ssniff A15742) for 4, 12, or 27 weeks beginning at 6-8 weeks of age, and were randomly assigned to groups by initial body weight. For liver harvest, mice were fasted for 6 h and sacrificed by cervical dislocation. Tissues were dissected, snap-frozen in liquid nitrogen, and stored at −80°C. For liver fractionation, mice were fasted for 4 h, sacrificed by cervical dislocation, and the liver was perfused with PBS via the portal vein for 2 min at 10 ml/min before dissection. For serum TH measurements, blood was collected at sacrifice and serum isolated by centrifugation at 10,000 × g for 10 min.

Protein correlation profiling data from mice with humanized livers fed a Chow or high-fat, high-fructose (HFHF) diet were obtained from Haas et al. (*27*); mouse model, diet and fractionation are described there.

### Triglyceride quantification

Hepatic triglyceride content was determined using the Triglyceride-Glo Assay (Promega, J3161) on liver lysates. Standards were prepared with 2% sodium deoxycholate (SDC) to match lysate conditions. Luminescence was measured on a Varioscan Lux plate reader (Thermo Fisher Scientific).

### Crude liver fractionation

Livers were perfused with PBS via the portal vein (2 min, 10 ml/min), harvested, minced, washed and covered with SHE buffer (250 mM sucrose, 10 mM HEPES, 1 mM EGTA, pH 7.2). Tissue was homogenized mechanically and centrifuged at 2,000 × g for 10 min at 4°C to pellet nuclei and unbroken cells. The supernatant including the fat layer was transferred to ultracentrifuge tubes and centrifuged at 100,000 × g for 35 min at 4°C. The fat layer was isolated using a tube slicer, resuspended in SHE buffer, and centrifuged at 10,000 × g for 30 min at 4°C to yield the LD fraction. The underlying cytosolic fraction was collected, and the pellet was resuspended in SHE buffer as the membrane fraction. LD fractions were resuspended in 100 µl SHE buffer, membrane fractions in 750 µl SHE buffer. Fractions for TH measurements were snap-frozen; fractions for D1 activity assays were supplemented with 10 mM DTT before freezing. This protocol was adapted from references (*33, 75, 76*).

### Primary hepatocyte isolation and culture

Primary hepatocytes were isolated from Chow-fed mice by collagenase perfusion as previously described (*77*). Briefly, following ketamine/xylazine anaesthesia, the liver was perfused through the vena cava with EGTA-containing buffer for 5-10 min, followed by collagenase solution for 10-15 min. The liver was removed and hepatocytes were released into suspension buffer, filtered through a 100 µm mesh, and washed twice by centrifugation at 50 × g for 5 min at 4°C. Cells were seeded at 1 × 10⁶ per 6-well plate in William’s Medium E supplemented with 10% FCS, 5% penicillin-streptomycin, and 100 nM dexamethasone, and allowed to adhere for 3 h with one PBS wash after 1 h. Where indicated, DGAT1 inhibitor T863 (Merck, SML0539, 5 µM) and DGAT2 inhibitor PF 06424439 (Tocris, 5 µM) were added 30 min prior to medium change. Cells were then cultured overnight in William’s Medium E with 10% FCS and 5% penicillin-streptomycin, with or without 0.5 mM BSA-oleate complex (Cayman, 29557-5) and DGAT inhibitors as above. Cells were subsequently treated for 5 h with 0.1 µM T3 (Sigma-Aldrich, T6397), 0.7 µM T4 (Sigma-Aldrich, T2376), or DMSO vehicle.

### RNA extraction and qPCR

Cells were washed with PBS and lysed in 500 µl TRIzol (Invitrogen, 15596018). RNA was extracted by addition of 120 µl chloroform, centrifugation at 12,000 × g for 15 min at 4°C, and purification using the RNA Clean & Concentrator-5 kit (Zymo Research, R1016) with on-column DNase treatment (Qiagen, 79254). One microgram of RNA was reverse-transcribed using the iScript cDNA Synthesis Kit (Bio-Rad, 1708891). qPCR was performed using PowerTrack SYBR Green Master Mix (Thermo Fisher Scientific, A46110) on a ViiaT 7 Real-Time PCR System (Applied Biosystems). *D1* mRNA expression was normalized to 18S rRNA using the following primers: 18S (forward: 5’-AGTCCCTGCCCTTTGTACACA-3’, reverse: 5’-GATCCGAGGGCCTCACTAAAC-3’) and D1 (forward: 5’-GGCAGGATCTGCTACAAGGGTAA-3’, reverse: 5’-CACGTGTCTAGGTGGAGTGC-3’). Relative D1 mRNA expression was calculated using the comparative Ct method (2^−ΔΔCt). ΔCt was determined as Ct(D1) − Ct(18S) for each well. For each hepatocyte preparation, ΔΔCt was referenced to the untreated control condition of the same preparation (DMSO, no oleic acid), which is therefore set to 1 by definition and carries no error. Each condition was measured in three technical qPCR replicates; these were averaged to give one value per hepatocyte preparation, and all statistical analyses were performed on these per-preparation means. Throughout, n refers to the number of independent hepatocyte preparations, each isolated from a separate mouse.

### Cell culture

McA-RH7777 (ATCC), HuH7 (ATCC), and HeLa cells (gift from M. Mann, MPI Munich) were cultured in DMEM GlutaMAX (Gibco, 31966021; McA-RH7777 and HeLa) or RPMI 1640 (Gibco, 61870036; HuH7), supplemented with 10% FBS (Gibco, A5256701) and 1% penicillin-streptomycin (Gibco, 15140122) at 37°C and 5% CO₂. For immunofluorescence or live-cell imaging, cells were seeded in µ-Slide 8-well chambers (Ibidi, 80826) 8 h before transfection. For membrane insertion assays, HeLa cells were cultured in high-glucose DMEM (4.5 g l⁻¹) with stabilized glutamine and sodium pyruvate (Dutscher), supplemented with 10% FBS and 1% penicillin-streptomycin, seeded in glass-bottom dishes (MatTek Corp.) 24 h before transfection, and analyzed 24 h post-transfection. Plasmid transfections were performed using Lipofectamine 3000 (Invitrogen, L3000008) or jetPEI (Polyplus, 10110N) according to the manufacturer’s instructions. For LD induction, cells were treated with 0.5 mM oleic acid-BSA complex (Cayman, 29557-5) in DMEM. All cell lines were routinely confirmed to be mycoplasma-free.

### Plasmids and cloning

A3Nt-mCherry and GPAT4-mCherry plasmids were kindly provided by Joachim Füllekrug (Heidelberg). Plasma membrane marker ConMem-sfGFP was kindly provided by Matthias Feige (*38*). The ER marker ERox_BFP was purchased from Addgene (#68126). hD1-U126C-tGFP was generated by site-directed mutagenesis of the D1 (NM_000792) Human Tagged ORF Clone (Origene, RG213135) (primers 5′-GGAAGTTGTACCTGcCCTTCATTTATGTTC-3′- and 5′-GAACATAAATGAAGGgCAGGTACAACTTCC-3′. The D1 (NM_000792) Human Tagged ORF Clone (Origene, RC213135) served as template for generation of hD1-U126C-FLAG. Fragment 1 comprised the FLAG tag and polyA sequence, while two additional fragments were PCR-amplified from hD1-U126C-tGFP, spanning (i) the region downstream of the polyA sequence to the ampicillin resistance cassette and (ii) the ampicillin resistance cassette to the linker downstream of hD1-U126C. The three fragments were assembled by Gibson assembly (NEB, E5510S). hD1-U126C-dH1-mCherry (hD1 AA33-249) and hD1-H1-mCherry (hD1 AA1-32) were generated from hD1-U126C-tGFP by directional TOPO cloning (pENTR™/D-TOPO™, Thermo Fisher Scientific, 45-0218) followed by Gateway LR recombination (Gateway™ LR Clonase™ II Plus, Thermo Fisher Scientific, 12538-120) into pDEST-mCherry-N1 (Addgene #31907). hD1-U126C-mCherry was assembled by Gibson assembly (NEB, E5510S) from three fragments derived from hD1-U126C-dH1-mCherry (mCherry to the kanamycin resistance cassette and from the kanamycin resistance cassette to the CMV promoter) and hD1-U126C-tGFP (CMV promoter to the linker downstream of D1). For hD1-H1-K11V-R12V-K27V-mCherry and hD1-H1-W09V-W14V-mCherry, the human D1 helix 1 sequence (AA1-32) carrying the indicated mutations was synthesized as single-stranded oligonucleotides (Eurofins Genomics), annealed, and cloned into pDEST-mCherry-N1 (Addgene #31907) by restriction-ligation cloning.

### Staining and immunofluorescence

For live-cell imaging, cells were imaged directly or stained with NucBlue (Invitrogen, R37605) and LipidTOX Deep Red (Invitrogen, H34477, 1:500) for 20-30 min or BODIPY493/503 (1:1000) for 10 min before imaging. For fixed-cell imaging, cells were washed twice with PBS, fixed in 4% paraformaldehyde in PBS at 37°C for 15 min, stained with NucBlue for 30 min, and mounted in ibidi mounting medium (Ibidi, 50001). For FLAG immunofluorescence, fixed cells were washed three times with PBS, permeabilized with 0.3% Triton X-100 in PBS for 5 min, and blocked in 3% BSA in PBS for 1 h at room temperature. Samples were incubated overnight with anti-DYKDDDDK rabbit monoclonal antibody (Cell Signaling Technology, 14793, 1:500) in 3% BSA, washed three times with PBS, and incubated for 1 h at room temperature with Alexa Fluor 647-conjugated donkey anti-rabbit IgG (Thermo Fisher Scientific, A31573, 1:1000), BODIPY493/503 (1:2000), and NucBlue. Samples were washed three times with PBS and mounted in ibidi mounting medium (Ibidi, 50001).

### Confocal imaging and image analysis

Immunostained samples and live cells were imaged using a Leica TCS SP5 II laser-scanning confocal microscope equipped with a 63× glycerol-immersion objective (HCX PL APO, NA 1.3). For ConMem colocalization experiments, cells were fixed in 4% PFA at 37 °C for 30 min, washed with PBS, and mounted in ibidi mounting medium (Ibidi, 50001). For membrane insertion assays of hD1-H1, hD1-H1-K11V-R12V-K27V, and hD1-H1-W09V-W14V, images were acquired on a Carl Zeiss LSM800 microscope using a 63× oil-immersion objective. BFP, NBD and mCherry were excited at 405, 488 and 561 nm, respectively, and detected at <500 nm, 510-550 nm and 580-650 nm. Z-stacks covering the entire object of interest were acquired with a spacing of 0.5-0.8 μm. Representative images from at least three independent experiments were processed in Fiji (ImageJ 1.54p) (*78*).

Background was subtracted using the rolling-ball algorithm (radius 50 px), and image display settings were adjusted as described in the respective figure legends. For colocalization analyses of D1 with A3Nt, GPAT4, and ConMem, fluorescence intensity profiles were obtained along indicated lines using the Plot Profile function, exported, min-max normalized, and plotted using Python. For membrane insertion analyses, ImageJ was used to quantify protein partitioning between ER membranes and LDs. Fluorescence intensities were measured along 5-pixel-wide line scans placed at ER and LD equators and fitted with Gaussian functions to determine maximal ER (I_ER) and LD (I_LD) signal intensities. I_ER was averaged from five measurements near the GERV equator, whereas I_LD was determined for individual LDs. Partition coefficients were calculated as I_LD/I_ER after subtraction of extracellular background fluorescence measured in a 100 × 100 pixel region. Based on signal-to-noise considerations, the detection limit for LD targeting was estimated to be ∼0.02. Data from at least three independent biological replicates were analysed using a Mann-Whitney test with Holm correction for multiple comparisons; **** indicates p < 0.0001 and ns indicates p ≥ 0.05. Data were visualized using ggplot2 (*79*) in R.

### GERV extraction and DEGERV generation

For membrane insertion assays of hD1-H1, hD1-H1-K11V-R12V-K27V, and hD1-H1-W09V-W14V, giant ER vesicles (GERVs) were generated 24 h after transfection of cultured HeLa cells. Cells were incubated in hypotonic medium (DMEM₂O, 5:95 v/v, pH 7.4) at 37 °C and 5% CO₂ for 15 min to induce swelling and formation of giant organelle vesicles. Cells were then mechanically lysed by extensive pipetting, and giant organelle vesicles, including ERox-BFP-positive GERVs, were isolated by filtration through a 10 μm filter. Droplet-embedded GERVs (DEGERVs) were generated as described previously (*49*). Briefly, an oil-in-hypotonic medium emulsion was prepared by mixing 8 μL triolein (Sigma-Aldrich, G7793) with 300 μL hypotonic medium, followed by sonication and vortexing. The emulsion, containing 2% (v/v) TAG-NBD (Setareh Biotech) for lipid droplet visualization, was gently mixed with the GERV suspension and incubated for 10 min at room temperature to allow DEGERV formation. Samples were deposited onto glass coverslips pretreated with 10% (w/w) BSA, washed five times with hypotonic medium, and imaged by confocal fluorescence microscopy.

### D1 activity assay

D1 activity was determined by an *in vitro* deiodination assay (*53, 80*). In short, liver homogenate, membrane, and LD fractions (100 µg protein per reaction) were incubated with ∼100,000 cpm ^125^I-labeled T4 (Isotope Institute, Budapest), 1 µM unlabelled T4 in PE buffer (0.1 M potassium phosphate, 1 mM EDTA, pH 6.9) containing 20 mM DTT at 37°C for 3 h. Activity was also determined in the presence of 1 mM propylthiouracil (PTU), a D1 inhibitor. Reactions were stopped on ice, and free ¹²⁵I released by deiodination was precipitated by addition of 30% horse serum followed by 10% trichloroacetic acid (TCA). Supernatant was counted on a Wizard2 2470 gamma counter (PerkinElmer). D1 activity was calculated by subtracting background from total cpm. Background was measured using HEK293 cells, which lack endogenous deiodinase activity. Activity was expressed as pmol·min⁻¹·mg protein⁻¹.

### Quantification of THs

THs were quantified by LC-MS/MS using a Sciex QTrap 5500 mass spectrometer coupled to an Agilent 1290 Infinity II LC system, as previously described (*51*). For liver tissue and fractions, sample preparation and clean-up were performed as previously described (*52*); input amounts varied by fraction: 100 µl for membrane, 200 µl for cytosol, ∼30 mg for LD (weighed due to high viscosity), and ∼100 mg for nuclear fraction. For serum samples, 40-60 µl was combined with 60 µl internal standard and 150 µl antioxidant solution (25 mg/ml each of ascorbic acid, citric acid, and DTT in water) and incubated at 4°C for 1 h. Proteins were precipitated by addition of 25 µl of 2 mol/l ZnCl₂ and 200 µl methanol, followed by incubation at 4°C for 30 min and centrifugation at 9,000 rpm for 10 min. The pellet was back extracted with 200 µl methanol/water (1:1, v/v) and the supernatants pooled. Lipids were removed by liquid-liquid extraction with 600 µl chloroform; the aqueous phase was collected and the chloroform phase back-extracted with 200 µl methanol/water (1:1, v/v). The combined aqueous extracts were diluted with 1.4 ml water, acidified to 2% (v/v) with H₃PO₄, and loaded onto Bond Elut Plexa PCX SPE cartridges (60 mg, 3 ml) preconditioned with methanol and water. Cartridges were washed with 2% formic acid followed by acetonitrile/methanol (1:1, v/v), and analytes eluted with 5% ammonia in acetonitrile/methanol (1:1, v/v). Eluates were evaporated to dryness at 40°C under a nitrogen stream and reconstituted in 60 µl water/acetonitrile (8:2, v/v); 10 µl was injected for analysis. Outliers in T3/T4 serum measurements were identified using Grubbs’ test and removed.

### Proteomics

Organelle fractions and tissue lysates were boiled at 95°C for 5 min at 1,000 rpm in 2% SDC buffer (2% sodium deoxycholate, 100 mM Tris-HCl, pH 8.5); samples used for D1 activity assays were supplemented with 10 mM DTT. Lysates were sonicated (Diagenode Bioruptor, 10-15 × 30 s on/off cycles), and protein concentration was determined by BCA assay (Thermo Scientific, 23225). Proteins were digested overnight at 37°C and 1,000 rpm with trypsin (Sigma, T6567) and LysC (Wako, 129-02541) at a 1:50 enzyme-to-protein ratio, then reduced and alkylated with 10 mM TCEP and 40 mM chloroacetamide at 40°C for 10 min in the dark. Peptides were acidified with an equal volume of isopropanol/2% TFA, centrifuged at 15,000 × g for 10 min, and desalted on triple-layer SDB-RPS StageTips (3M Empore). Peptides were washed sequentially with 1% TFA in ethyl acetate, 1% TFA in 30% methanol, and 0.2% TFA, then eluted with 80% acetonitrile/5% ammonia. Eluates were lyophilized and reconstituted in 10 µl of MS loading buffer (2% acetonitrile, 0.1% TFA).

LC-MS/MS was performed on an Orbitrap Exploris 480 with nano-electrospray ionization and FAIMS (CV50) coupled to an EASY-nLC 1200 HPLC system (Thermo Fisher Scientific). Peptides (500 ng) were separated on 50 cm × 75 µm columns packed with ReproSil-Pur C18-AQ 1.9 µm resin (Dr. Maisch) at 60°C using a binary gradient of 0.1% formic acid (buffer A) and 80% acetonitrile/0.1% formic acid (buffer B) at 300 nl/min. The gradient ran from 5% to 45% buffer B over 45 min followed by a wash at 95% buffer B. Data were acquired in data-independent acquisition (DIA) mode over 1 h, comprising one MS1 scan (300-1,650 m/z; resolution 120,000 at 200 m/z; AGC target 300%; maximum ion fill time 45 ms) followed by 33 MS2 scans with variable window sizes (resolution 15,000; AGC target 1,000%; HCD collision energy 30%; fill time 22 ms). Spectra were collected in profile mode under positive polarity.

## Bioinformatics

### Figure generation and statistical analysis

Figures were assembled in Adobe Illustrator (Adobe Inc.) and partly generated using BioRender.com. Microscopy images were processed and quantified in Fiji (ImageJ v1.54p) (*78*). Data processing, statistical analysis and visualization were performed in Python (v3.11.5) using matplotlib (*81*), seaborn (*82*), pandas (*83*) and numpy (*84*), and R (v4.4.3) (*85*) packages ggplot2 (*79*), car (*86*), limma (*87*), tidyverse (*88*), outliers (*89*), and emmeans (*90*).

The statistical test, the definition of n, the measure of center and the meaning of error bars are given in the respective figure legend. Two-way analyses of variance were fitted as linear models with type II sums of squares (car); post-hoc comparisons were planned contrasts on estimated marginal means (emmeans) with Holm correction for multiple testing. Outliers were identified using Grubbs’ test (outliers package) applied separately to serum T3 and serum T4 within each diet × timepoint group; two animals were identified and excluded from all serum thyroid hormone analyses (Fig. 5B, C, G and Fig. S5H).

### Sequence analysis and subcellular localization prediction

Multiple sequence alignment was performed using MAFFT (*91*) with default parameters in Jalview (version 2.11.5.0) on human, mouse, rat, cat, dog and pig D1 amino acid sequences obtained from UniProt. For the analysis, the selenocysteine at position 126 was substituted with cysteine. Subcellular localization and membrane association were predicted using DeepLoc 2.1 (*39*) (high-quality model, long output format) for the eukaryotic D1 protein.

### Helical wheel projections

Helical wheel projections, hydrophobic moments (µH) and dipole orientations of D1 H1 and the indicated mutants were calculated using HeliQuest (*92*) with default settings for an α-helix.

### MD methods

The structure of D1 was predicted using AlphaFold3 (*93*) because no experimentally determined structure was available. The bilayer and LD systems were constructed using mstool (*94*). The molecule of interest (T3, T4, N-terminal helix, or D1) was initially placed in the aqueous phase to monitor its spontaneous association with either a phospholipid monolayer or bilayer. The simulation details are summarized in Table 1.

**Table 1.**
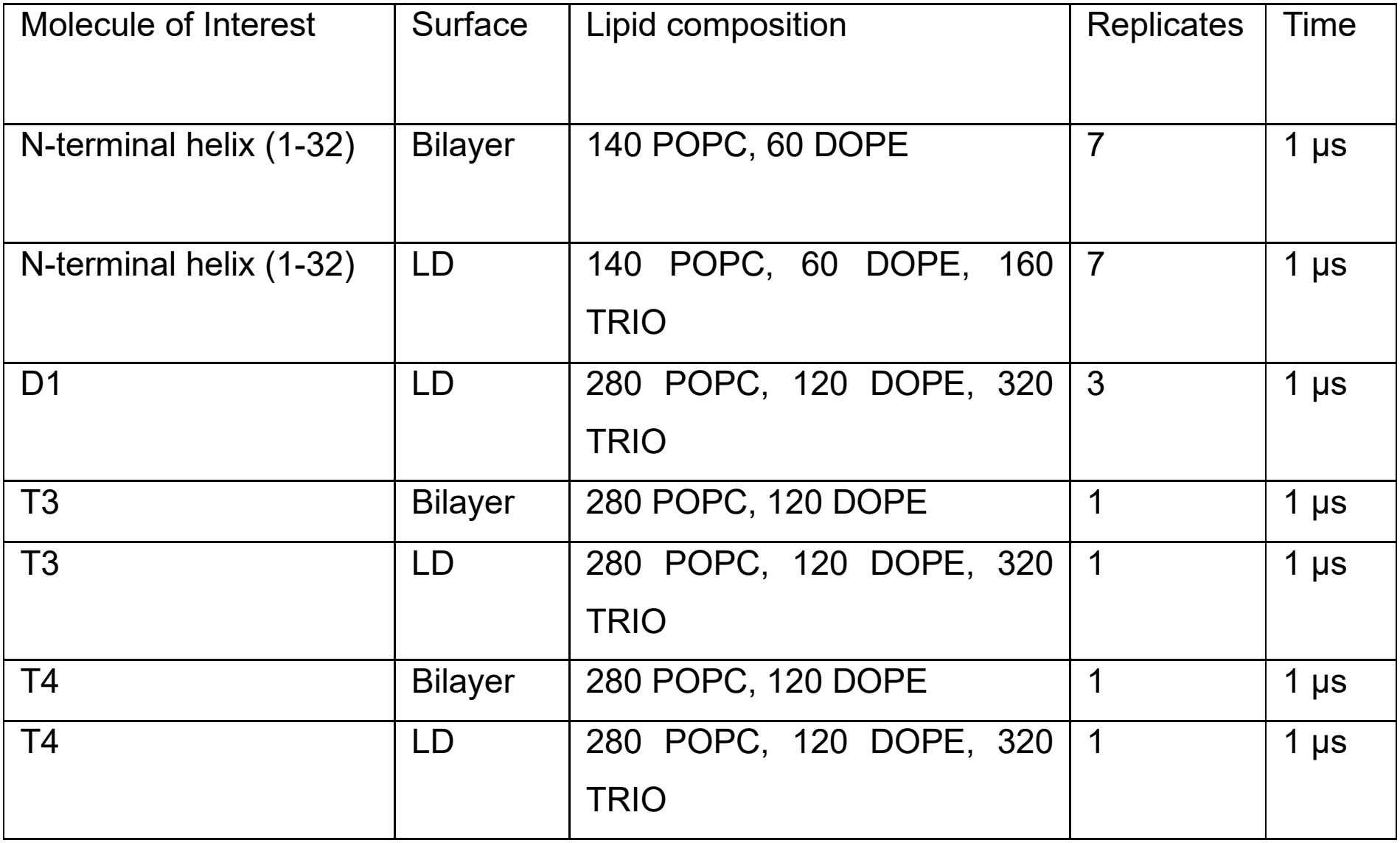
MD simulation details.

| Molecule of Interest | Surface | Lipid composition | Replicates | Time |
|---|---|---|---|---|
| N-terminal helix (1-32) | Bilayer | 140 POPC, 60 DOPE | 7 | 1 µs |
| N-terminal helix (1-32) | LD | 140 POPC, 60 DOPE, 160 TRIO | 7 | 1 µs |
| D1 | LD | 280 POPC, 120 DOPE, 320 TRIO | 3 | 1 µs |
| T3 | Bilayer | 280 POPC, 120 DOPE | 1 | 1 µs |
| T3 | LD | 280 POPC, 120 DOPE, 320 TRIO | 1 | 1 µs |
| T4 | Bilayer | 280 POPC, 120 DOPE | 1 | 1 µs |
| T4 | LD | 280 POPC, 120 DOPE, 320 TRIO | 1 | 1 µs |

All-atom MD simulations were performed using GROMACS v.2024 (*95*) with the CHARMM36m (C36m) protein and CHARMM36 lipid force fields (*96*). T3 and T4 were parameterized by CGenFF (*97*) through CHARMM-GUI (*98*). GROMACS-compatible CHARMM force field parameters were obtained through CHARMM-GUI. Simulations used the 1.2 nm cutoff distance with a force-switching function between 1.0 nm and 1.2 nm. Simulations were integrated with a 2-fs timestep. The long-range electrostatic interactions were evaluated with the Particle Mesh Ewald algorithm (*99*), with the real-distance cutoff set to be 1.2 nm. Every bond involving a hydrogen atom was constrained using the LINCS algorithm (*100*). The Nose-Hoover thermostat was used to maintain a temperature of 310 K with a coupling time of 1 ps (*101, 102*). The semi-isotropic Parrinello-Rahman barostat was used to maintain a pressure of 1 bar with a compressibility of 4.5 × 10^-5^ bar^-1^ and a coupling time constant of 5 ps (*103*).

Umbrella sampling (US) was performed to quantify the preference of the N-terminal helix for the two surfaces (*104*). The collective variable (CV) was the distance between the center of mass of the helix Cα atoms and that of the phosphorus atoms in the binding leaflet. Thirty-one windows, spaced by 0.1 nm, from –1.0 to 2.0 nm were simulated with a harmonic restraint constant of 500 kJ/mol/nm². Each window was run for 200 ns. The starting configuration for each window was generated by identifying, from the unrestrained simulation trajectory, the frame whose collective variable value was closest to the target value of that window. Biased simulations were carried out using PLUMED (*105*) with the GROMACS engine. The first 120 ns was discarded as equilibrium, and the remaining 80 ns was divided into five consecutive 16-ns blocks. A potential of mean force (PMF) was computed from each block using WHAM (Grossfield, Alan, “WHAM: the weighted histogram analysis method”, version 2.1.0, http://membrane.urmc.rochester.edu/wordpress/?page_id=126). Simulations were analyzed by MDAnalysis and visualized with ChimeraX (*106*).

The insertion depth of T3 or T4 was measured as the distance along the z-axis between the average position of the phosphorus atoms in the binding leaflet and the CA atom of the ligand (i.e., the atom connected to the NH₃⁺ and COO⁻ groups). The simulations were run for 1 μs and divided into five equal length subtrajectories. The block average of the five mean insertion depths and the corresponding block standard deviation are shown in the figures.

### Proteomics data processing

DIA raw files were processed using Spectronaut (v19.0 or v20.0; Biognosys) with direct DIA against the UniProt mouse database (UP000000589_10090_2020) including contaminants. Standard parameters were applied: trypsin digestion, 7-52 amino acid peptides, up to two missed cleavages, fixed carbamidomethylation, variable methionine oxidation and N-terminal acetylation, MaxLFQ quantification (*107*) with up to three top peptides and precursors per protein, 1% q-value cutoff, and cross-run normalization. For D1 activity normalization, iBAQ values were extracted in Perseus (v1.6.15.0), log₂-transformed, median-centered, and back-transformed to linear scale; specific D1 activity was calculated by dividing measured activity (pmol·min⁻¹·mg protein⁻¹) by normalized D1 iBAQ values. Differential abundance analysis was performed using R (Bioconductor). LFQ intensities were log₂-transformed and median-centered per sample; missing values were imputed using a left-shifted normal distribution (downshift 1.8, width 0.3 SD). Proteins with fewer than three valid values in all groups, intensity below 100, or coefficient of variation above 100% were removed beforehand. Differential abundance was assessed per fraction or time point using limma (*87*) with Benjamini-Hochberg FDR correction; proteins with |log₂FC| > 0.5 and FDR < 0.05 were considered significantly regulated. Serum LFQ intensities were log₂-transformed without further normalization or imputation. Proteins with fewer than four valid values across all 35 samples or annotated as contaminants were excluded. Missing values for individual proteins per sample (e.g. Serpina7/TBG 27w GAN, n=3 of 7) were retained as not detected. Differential abundance analysis was performed on this non-normalized, non-imputed dataset using the limma package in R. For each timepoint independently, a linear model was fitted with diet as the sole factor, and the contrast GAN vs. Chow was tested using empirical Bayes moderation (eBayes). P-values were corrected for multiple testing using the Benjamini–Hochberg false discovery rate (FDR). Proteins with FDR < 0.05 were considered significantly regulated.

### Organelle Proteomics data processing

Subcellular protein localization was analyzed using the C-COMPASS pipeline (*27*), which integrates protein correlation profiling across biochemical fractionation gradients with neural network-based compartment classification to assign proteins to subcellular compartments and calculate fractional compartment contributions (fCC values) for each protein. Visualization was performed in Python (v3.11.5) using matplotlib, seaborn, pandas, and numpy. Median-normalized intensity profiles across gradient fractions were plotted as line graphs for D1 and organelle markers (ER, LD) as defined by C-COMPASS marker assignments; shaded areas represent the 95% confidence interval of the median-normalized intensity across all organellar marker proteins per fraction. Compartment-specific fCC values for D1 are displayed as stacked bar charts, with each segment representing the proportional contribution of one compartment; compartments with fCC = 0 were excluded. For the HFHF condition overview, median marker profiles are shown with interquartile range (25^th^-75^th^ percentile).

## Data availability

Proteomics raw data will be deposited on PRIDE.

## Acknowledgement

We thank Matthias Feige, Niklas Mejhert, Robert Farese and Tobias Walther and all members of the Krahmer lab for the valuable discussions and Joachim Füllekrug and Matthias J. Feige for sharing plasmids. We thank Daniel Brandt and Daniela Hass for technical assistance. These studies were supported by DFG Emmy Noether (KR5166/1-1 to N.K.), DFG FOR5815 “Lipid Droplet Heterogeneity” (KR5166/2 to N.K.), the European Foundation for the Study of Diabetes (Future Leader Award NNF20SA0066171 to N.K.), the National Research, Development and Innovation Fund of Hungary (NKFI Advanced 153242 to B.G.). A.R.T was funded by ANR-24-CE15-1656 MardiDROP.

## Author contributions

E.M.T. and N.K. conceived and conducted the project and wrote the manuscript. S.K. performed MDS. A.R.T. and A.D. performed in vitro assays. P.M. and B.G. contributed D1 activity assays. M.D.A., M.H.A. and T.D.M. quantified THs. P.K., C.Y.P., Y.K. A.Z. supported in vivo experiments. A.M. performed serum proteomics. All authors contributed to the discussion.

---

**Figure S1.**
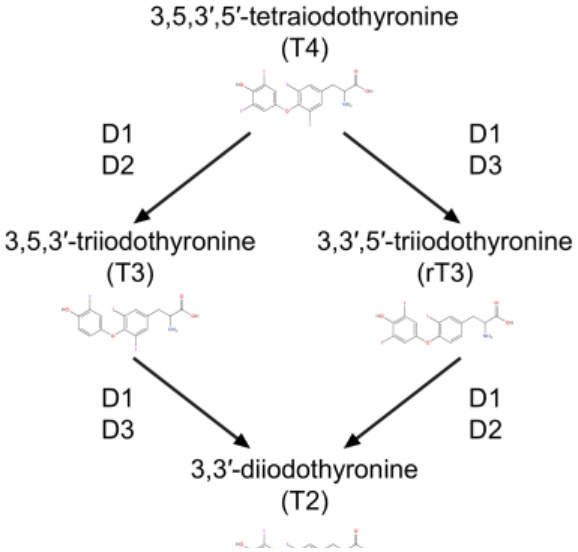
Scheme of deiodinase conversion steps. T4 can be converted into T3 via D1 or D2 or into rT3 via D1 or D3. D1 and D3 can also convert T3, and D1 and D2 can convert rT3, into T2.

**Figure S2.**
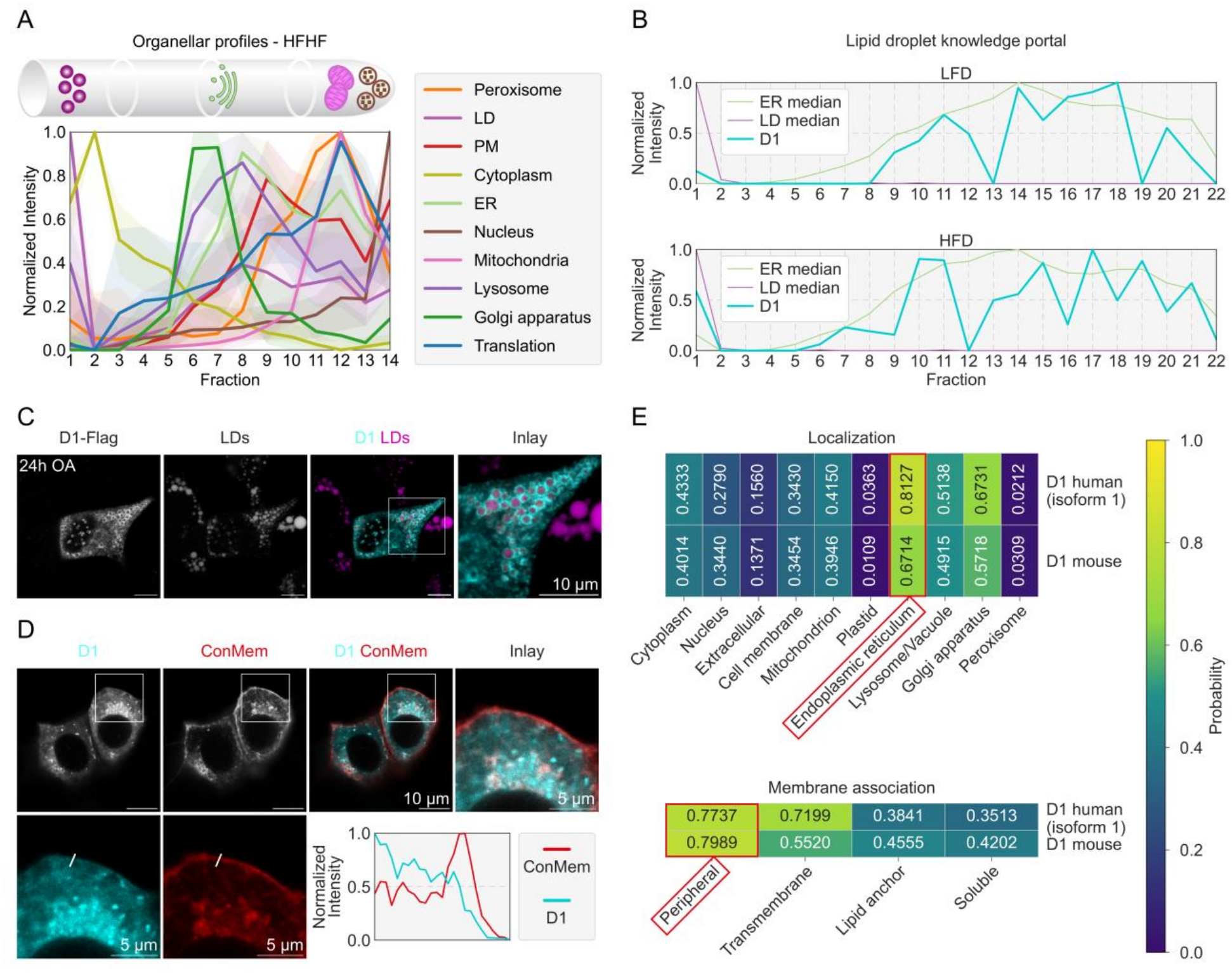
D1 localizes to LDs. (A) Schematic of protein correlation profiling (PCP). Organelles from tissue (humanized mouse liver, HFHF diet or low fat diet (LFD)) are separated by sucrose density centrifugation; fractions are collected and analyzed by LC-MS/MS-based proteomics to generate abundance profiles indicative of subcellular localization. Representative organelle marker profiles are shown. The C-COMPASS pipeline uses neural networks trained on marker protein profiles to predict protein localization based on distribution patterns. (B) Protein correlation profiles of D1 from mouse liver tissue, overlaid with median organelle marker profiles for ER and LDs from Krahmer et al. (*28*) under LFD and HFD conditions for 12 weeks. Protein abundance (scaled 0-1) is plotted across density gradient fractions. The D1 profile represents the median of 3 biological replicates. Organelle marker profiles represent the median of marker sets. (C) Confocal imaging of fixed McArdle cells expressing hD1-U126C-FLAG, stained with anti-FLAG antibody and BODIPY 493/503 following 0.5 mM OA treatment for 24 h. Scale bars, 10 μm. (D) Confocal imaging of fixed McArdle cells expressing hD1-U126C-mCherry together with ConMem-sfGFP after 0.5 mM OA treatment for 24 h. Scale bars, 10 μm; insets, 5 μm. Line plots show fluorescence intensity profiles across indicated regions. (E) Heatmap of DeepLoc 2.1 prediction probabilities for subcellular localization and membrane association.

**Figure S3.**
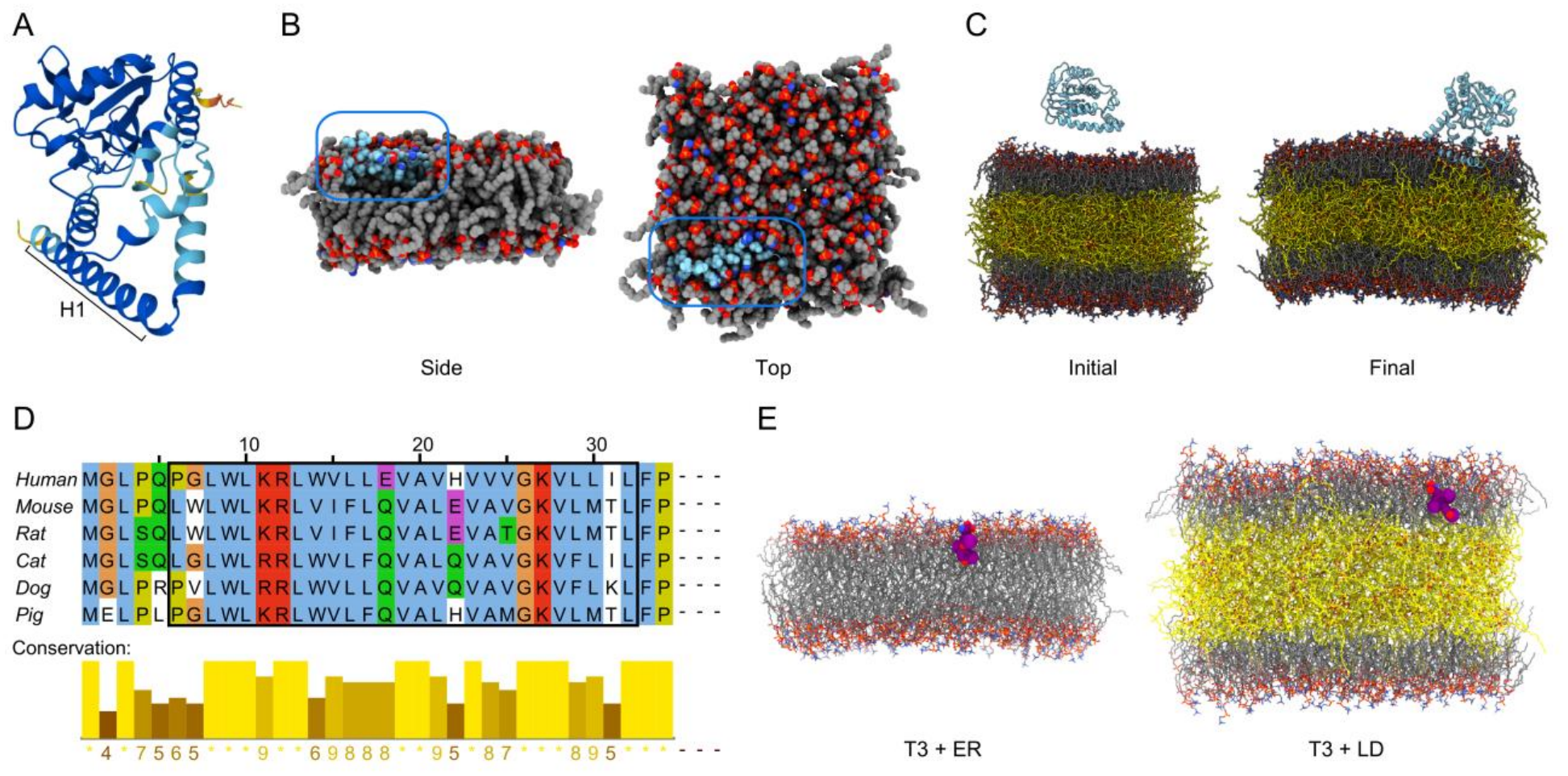
MD simulations indicate monolayer preference of the conserved D1 N-terminal helix. (A) Predicted structure of D1 generated by AlphaFold, shown as a ribbon diagram (AlphaFold Database, A0A0R4J110). The model is colored by per-residue confidence score (pLDDT), ranging from dark blue (high confidence) to red (low confidence). N-terminal hydrophobic segment (residues ∼6-32) is marked by a bracket (H1). (B) All-atom MD simulations of the D1 N-terminal helix (H1) in a phospholipid bilayer; side and top views are shown, with H1 highlighted (box). (C) All-atom MD simulations of full-length hD1 in a membrane environment. Representative snapshots at 0 and 1 μs illustrate the protein’s membrane association and orientation relative to the lipid interface. D1 is depicted in cyan, lipids in grey, TAG acyl chains in yellow, and glycerol groups in red. (D) Sequence alignment of the D1 N-terminal membrane helix (H1) across mammals, highlighting conservation of hydrophobic and amphipathic residues. (E) All-atom MD simulations showing insertion of T3 into a LD monolayer containing 5 mol% triglycerides or a phospholipid bilayer. Side views at 300 ns are shown. T3 is depicted in purple (nitrogen in blue, oxygen in red). Lipids are depicted in grey, TAG acyl chains in yellow and glycerol groups in red. All MD simulations were performed in triplicate using all-atom force fields with periodic boundary conditions, explicit solvent, and ion concentrations adjusted to physiological conditions.

**Figure S4.**
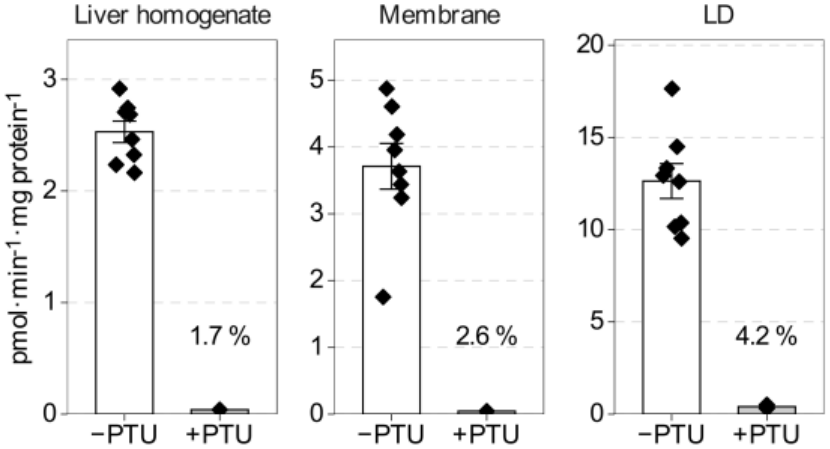
PTU sensitivity of D1 activity. D1 activity in liver homogenate, membrane fraction and lipid droplet (LD) fraction of HFD-fed mice (12 weeks), measured without (−PTU) and with 1 mM propylthiouracil (+PTU). Without PTU, bars show mean ± SEM of n = 8 mice; diamonds show individual mice. With PTU, single samples are shown (liver and membrane n = 1, LD n = 2). Percentages give the residual activity with PTU relative to the same sample without PTU (LD: mean of two samples). No statistical test was performed because of the small n with PTU.

**Figure S5.**
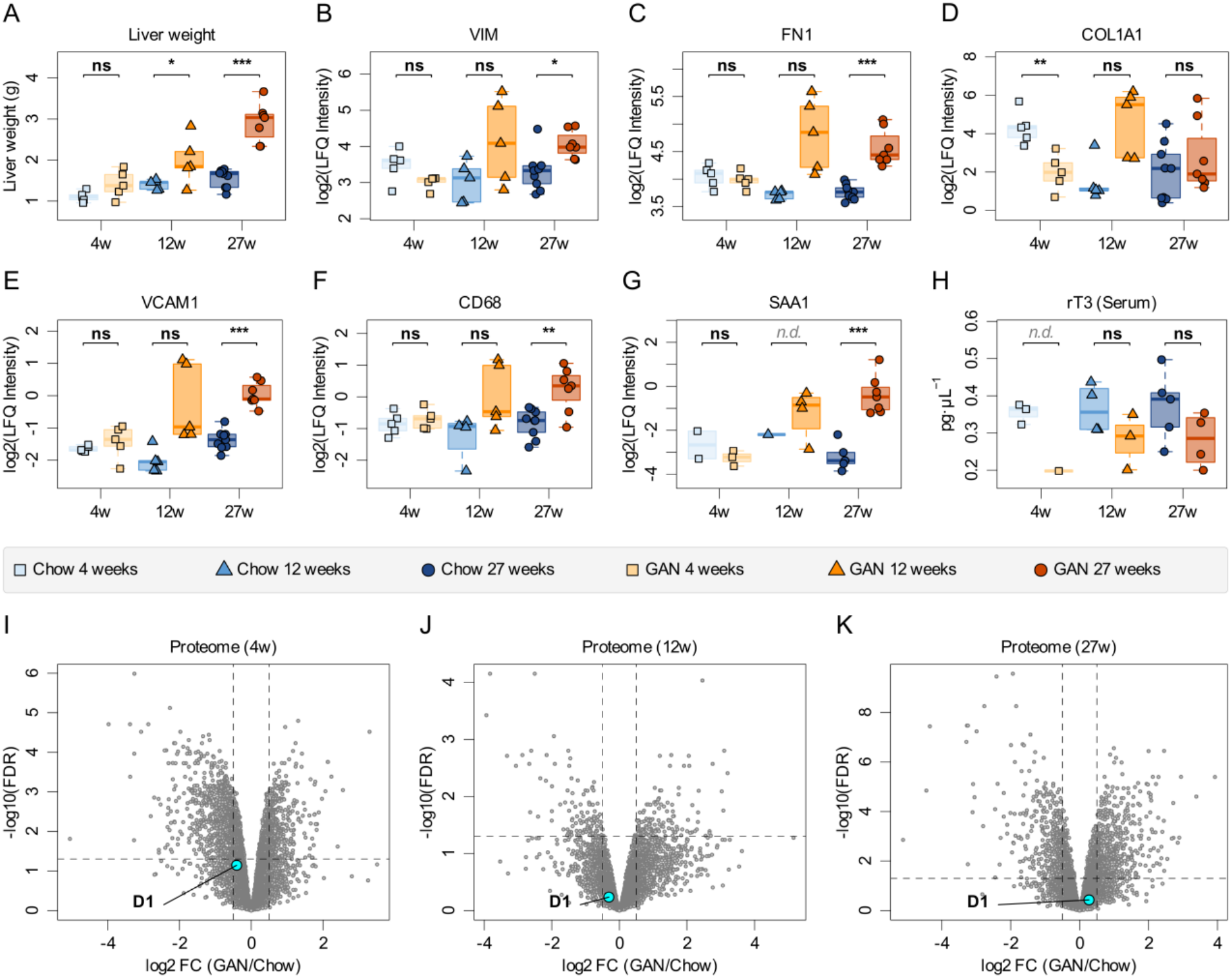
Characterization of TH metabolism during MASLD progression in mice on GAN diet. (A) Liver weights across the indicated time points. (B-D) Quantification of fibrosis-associated proteins based on liver proteomics across the indicated time points compared to controls. (E-G) Quantification of inflammation-associated proteins based on liver proteomics across the indicated time points compared to controls. (H) Serum reverse T3 (rT3) levels measured by LC-MS/MS at 4, 12, and 27 weeks of GAN diet compared to controls. (I-K) Volcano plots of the liver proteome of GAN diet-fed mice compared to age-matched controls at the indicated time points (log2 fold change GAN/Chow versus –log10 (FDR); D1 is highlighted and is not significantly changed at any time point. Box plots indicate the median (center line), interquartile range (box), and 1.5× interquartile range (whiskers); n = 1-9 biologically independent animals per group (liver, plasma: n = 5-9; serum: n = 1-5). Statistical significance was determined by two-way ANOVA with post hoc emmeans test, Holm correction with 3 contrasts (*** p<0.001, ** p<0.01, * p<0.05, ns p≥0.05). Protein abundance was compared between GAN and Chow per timepoint using limma with empirical Bayes moderation; p-values were adjusted by the Benjamini–Hochberg procedure (FDR). Brackets indicate FDR; n.d., not determined (fewer than 2 values per group).

